# How extreme is infectious disease superspreading in animal social networks?

**DOI:** 10.64898/2026.11.27.768885

**Authors:** Nitara Wijayatilake, Amy B. Pedersen, Shweta Bansal, Matthew Silk

## Abstract

Superspreading, characterised by disproportionate transmission by a minority of individuals, can shape outbreaks in humans and animals, yet the conditions driving transmission heterogeneity across different social systems remain poorly understood. Superspreading is often described by the “20-80 rule” or Pareto principle, in which 20% of infected individuals are responsible for 80% of infections. However, the extent to which social behaviour alone can generate superspreading across species and social systems remains unresolved. Here, we use a comparative analysis based on simulations of infectious disease spread across real-world animal social networks to quantify transmission heterogeneity, and assess how it varies across social behaviour and pathogen characteristics. We find that transmission heterogeneity was often present but generally sub-Pareto; instead, on average 32% of individuals caused 80% of infections. Variation in transmission heterogeneity was partly explained by network structure, with higher degree heterogeneity and higher density driving more skewed transmission. Correspondingly, social behaviours such as fluid-exchange and indirect association networks showed more heterogeneous degree distributions, although tended to be less dense, suggesting that some behaviours may be more likely to generate superspreading under particular combinations of network traits. However, variation in social behaviour alone had limited power to predict superspreading in these real-world networks. Together, our results indicate that supercontactors are likely to be insufficient for superspreader dynamics in the absence of either variation in infectiousness (i.e. supershedding), temporally dynamic contact structures, or higher-order/complex contagion processes, and suggest that predicting superspreading in wild populations using contact networks alone may be extremely challenging.

**Significance:** Superspreading, where a few individuals drive most disease transmission, is often assumed to follow a “20-80 rule.” We isolate the effect of variation in social behaviour, using simulations of infectious disease spread across hundreds of real animal social networks, and show that this extreme pattern is rare: on average, closer to a third of individuals account for 80% of transmission. We find that superspreading emerges when networks combine high variation in contact with sufficient density, a specific structural combination that few real animal networks possess, even among behaviours like mating that typically generate uneven contact patterns. Hence, predicting superspreaders from social behaviour alone is challenging, since the complex, layered nature of real animal societies means contact patterns may rarely align with the conditions needed to generate extreme transmission skew.

---

The spread of directly transmitted infectious diseases is strongly shaped by host social structure (1). Many early epidemiological models treated all susceptible hosts as contributing equally to infectious transmission, but individual heterogeneity in contacts and infectiousness is now recognised as a central driver of outbreak dynamics (2–4). Superspreading, in which few individuals contribute disproportionately to the number of new infections in a population, has drawn considerable attention, partly because of the disease management implications of being able to target disease control to a few individuals (5, 6). Such individual-level heterogeneity can arise through multiple biological mechanisms, including differences in pathogen shedding, symptom expression, duration of infectiousness, and variation in contact behaviour (7–10). A classic illustration of superspreading in humans is Typhoid Mary (Mary Mallon), who, by occupying a high-contact role as a cook while asymptomatically carrying *Salmonella typhi*, is reported to have infected approximately 51 other people, far exceeding the typical estimates of the basic reproduction number (*R*_0_) 2.5 for typhoid. (11).

Sources of individual-level variation can be broadly grouped according to whether they affect an individual’s infectiousness or their opportunities to transmit infection through contacts. Superspreading can therefore arise through one or both of two key mechanisms: heterogeneity in infectiousness (‘supershedding’) and heterogeneity in contact behaviour (‘supercontacting’) (10). Supershedders are likely to have higher transmission potential by shedding more infectious particles than the population average, thereby increasing the probability of transmission given a contact (12, 13). For example, experimental helminth infections in mice have revealed shedding rates that vary by several orders of magnitude among individuals, illustrating how a small subset of hosts may have disproportionately high transmission potential (9, 14). In contrast, supercontactors increase the number of opportunities for transmission by occupying central positions in social networks and interacting with many partners, structuring the realised contact opportunities through which infectious individuals can transmit. Yet, because shedding is only a proxy for infectiousness and transmission events are rarely observed directly in natural systems, the relative contributions of behavioural variation and variation in infectiousness to realised transmission remains poorly resolved. Epidemiological tracing is notoriously challenging (15). Very few studies have directly reconstructed superspreading events in animal populations (16). Instead, most evidence for heterogeneity in individual transmission comes from models that infer transmission from measurable proxies (17–19). The lack of empirical studies makes it difficult to determine whether the extreme heterogeneity characteristic of superspreading can arise from variation in social behaviour alone, or whether additional sources of individual variation in infectiousness are required. Simulation studies provide a means to investigate the contribution of social behaviour by controlling individual-level transmission parameters, while allowing stochastic variation in transmission outcomes, thereby testing the extent to which animal social network structure can generate superspreading.

Among-individual variation in transmission-relevant behaviour plays a critical role in shaping transmission dynamics by structuring who contacts whom, and how frequently (20, 21). Individual differences in how frequently individuals interact with others generate variation in the number of social contacts each individual has (their degree), giving rise to diverse social network structures across populations. Consequently, degree distributions (the distribution of the number of contacts per individual in a social network) can range from relatively homogeneous-where individuals maintain similar numbers of contacts-to highly heterogeneous, hub-dominated structures in which a small number of individuals hold many connections while most hold few (22–24). Differences in social network structure can therefore lead to different outbreak dynamics, even under identical pathogen characteristics (24, 25). In highly heterogeneous, hub-dominated networks, a small number of highly connected individuals can act as supercontactors capable of infecting many others, producing strongly skewed transmission. Such transmission heterogeneity can fundamentally reshape outbreak dynamics, increasing the likelihood of stochastic fade-out while facilitating rare but explosive epidemic growth (26, 27). Therefore, identifying when such contact heterogeneity arises is key to predicting outbreak dynamics and informing disease control strategies (28, 29). In particular, theory suggests that when highly connected or highly infectious individuals can be identified predictively, targeted interventions focused on these individuals may substantially improve outbreak control efficiency compared to untargeted strategies (26). Understanding the network structures that give rise to such transmission heterogeneity is therefore central to predicting and mitigating epidemic spread.

Defining what constitutes superspreading has proven challenging, often relying on arbitrary thresholds. For example, at an individual level, superspreaders have been classified as any individual responsible for more secondary infections than a predefined threshold (30). However, relying on fixed thresholds limits comparability across host species, populations, and disease systems. A more useful and intuitive measure at the population or network level is the Pareto principle, or 20-80 rule, which posits that superspreading is present when 20% or fewer individuals in a population account for 80% of infectious disease transmission (3). In practice, the Pareto principle captures the degree of skew in transmission rather than a universal benchmark, and many pathogens deviate from the canonical 20-80 pattern (31). For example, SARS-CoV-1 and SARS-CoV-2 exhibit highly concentrated secondary transmission, whereas pneumonic plague and smallpox display comparatively more homogeneous transmission patterns (26, 32). These differences indicate that transmission heterogeneity lies on a continuum, and may be better characterised by its distribution across outbreaks. Because social systems vary widely in how contacts are distributed among individuals, comparing them along a gradient of transmission inequality can allow us to assess when social structure generates extreme skew in infectious disease transmission.

Different types of social behaviour shape contact patterns in distinct ways, creating varied differences in social network structure and, consequently, in opportunities for infectious disease transmission. Social interactions encompass a wide range of different social behaviours that differ in how they may influence transmission across different pathogens. In humans, these include physical contact networks, communication or information-sharing networks, sexual contact networks, and shared space-use or co-presence networks (33). Analogously, animal societies exhibit a diverse range of social behaviours such as mating, grooming, dominance interactions, physical contact, spatial proximity, and indirect space use (24, 34). These behaviours vary in their time investment, energetic cost, and constraints on social partner choice, and consequently can give rise to markedly different social network structures (35, 36). Comparative resources such as the *Animal Social Network Repository* (ASNR), which collate hundreds of networks across taxonomic groups and social behaviour types, enable systematic investigation of how behavioural context shapes social network structure (37). Previous comparative work has shown that social behaviour type strongly predicts network structure (38). For instance, networks formed through fluid-exchange and indirect association behaviours tend to be less densely connected and exhibit higher degree heterogeneity than physical or non-physical close contact networks (38). Because social behaviour shapes network structure, and network structure in turn governs disease dynamics, we would therefore expect variation in behaviour to influence the emergence of transmission heterogeneity and make the extent of superspreader dynamics predictable. However, many theoretical findings are derived from large synthetic networks, and it remains unclear how well these patterns translate to smaller empirical systems with more moderate degree distributions (39) where stochasticisity may overwhelm deterministic effects of network structure (40). Consequently, in real-world systems with diverse behavioural interactions and network structures, we still lack a clear test of how common superspreading is, which behaviours and network structures most strongly predict it, and how much variation in transmission heterogeneity these features explain. Testing these assumptions will allow us to ask whether behaviour is a sufficient predictor of superspreader dynamics in real animal populations, and how well this holds across a comparative set of empirical systems.

To address this gap, we use an empirically-grounded, comparative approach to investigate how variation in social behaviour shapes the emergence of superspreading in animal populations. We use over 400 real-world animal social networks from the ASNR, spanning multiple host species and behavioural types (34, 37). We apply computational simulations of infectious disease spread to track transmission outcomes and quantify the extent of transmission heterogeneity that arises. By combining empirical social network data with computational simulations, we capture the structural diversity of natural social systems while uniquely retaining the ability to directly track transmission dynamics. Specifically, we address four main objectives: (i) to characterise the prevalence and magnitude of transmission skew across outbreaks; (ii) to identify which structural features of social networks are most strongly associated with the emergence of superspreading, and how much variation in superspreading they explain in real-world networks; (iii) to confirm how different social behaviour types give rise to distinct network structures; and (iv) to determine how pathogen traits, transmissibility and recovery rate, modulate the emergence of superspreading in these different contexts (26, 41). We explore whether behavioural variation is sufficient to generate 20-80 Pareto transmission patterns. We expect degree heterogeneity to be the primary structural feature associated with the emergence of superspreading, and that social behaviour type will predict distinct network structures (38). Our study enables an integrated evaluation of how social behaviour, network structure, and pathogen traits jointly influence the emergence of infectious disease superspreading in animal social systems. We show some transmission heterogeneity emerges across our sample of networks, but rarely reaches the extreme 20-80 patterns often used to define superspreading. Behavioural context also matters, with fluid-exchange and indirect association networks tending to produce more heterogeneous transmission patterns, although structural predictors such as degree heterogeneity explain only a limited portion of variation in realised transmission. This suggests that superspreading is likely to emerge most strongly from particular combinations of network traits, especially in networks that are simultaneously highly heterogeneous and sufficiently dense to sustain extensive transmission.

## Results and Discussion

### Heterogeneity in transmission

Our results show some heterogeneity in infectious disease transmission outcomes across simulated outbreaks. However, this heterogeneity does not consistently conform to the conventional 20–80 Pareto pattern of superspreading. Instead, outbreaks were predominantly sub-Pareto, with more than 20% of individuals required to account for 80% of secondary infections. In fact, fewer than 1% of outbreaks met the 20-80 threshold. On average, approximately 32% of individuals accounted for 80% of secondary infections, indicating moderate but unequal transmission across individuals within networks. (42) identified, in a homogeneous static network, 80% of the population accounts for 80% of the contacts. While transmission is frequently skewed away from what would be expected with homogeneous mixing, the degree of concentration of transmission across individuals is typically substantially weaker than that implied by strict Pareto (20-80) superspreading. Consequently, we encourage greater focus on transmission heterogeneity as a continuum of skew, rather than in binary terms of “superspreading” versus “non-superspreading”, as this obscures meaningful variation. The negative-binomial dispersion parameter, *k*, provides an alternative continuous measure of transmission heterogeneity, with lower values indicating greater overdispersion (26). In our study, we calculated the method-of-moments estimate of *k* and found it to be strongly correlated with Pareto-based measure of transmission heterogeneity (*ρ*= 0.71). We therefore use the Pareto measure here as an intuitive and widely recognised benchmark for characterising transmission heterogeneity. Not having fixed superspreading thresholds may provide a more informative basis for comparison across networks, host-pathogen systems, and epidemiological contexts, particularly as some may exhibit more or less heterogeneity than expected (43). This may also have important implications for disease management, as the effectiveness of targeted control strategies will depend on the extent of transmission heterogeneity within a system (26, 44).

Figure 1 shows the proportion of individuals required to account for 80% of infectious disease transmission across categories of social behaviours. For all behaviour types, this proportion lies well to the right of the Pareto benchmark (sub-Pareto), indicating consistently less transmission heterogeneity than expected under the conventional superspreading definition. Although no type of social behaviour consistently approaches extreme superspreading, they differ in the variability of transmission outcomes across outbreaks. Fluid-exchange and indirect association networks displayed broader transmission distributions, potentially reflecting the combination of high degree heterogeneity and relatively sparse connectivity of these network types. Indirect association networks may similarly reflect environmentally mediated or indirect-contact transmission routes, such as faecal-oral or shared-resource transmission, where transmission opportunities are likely to be more spatially and temporally sporadic (38). The broad variability observed in these network types suggests that realised superspreading emerges from interactions between network structure and pathogen traits. In particular, pathogens transmitted through fluid-exchange networks may compensate for sparse or infrequent transmission opportunities through longer infectious periods or higher transmissibility (38). In contrast, some of the clearest empirical examples of extreme superspreading, including SARS and measles, arise from respiratory pathogens transmitted through more frequent direct contact opportunities (26). This suggests that network shape alone may be insufficient to generate extreme superspreading without pathogen characteristics that allow transmission opportunities to consistently result in secondary infections.

**Fig. 1.**
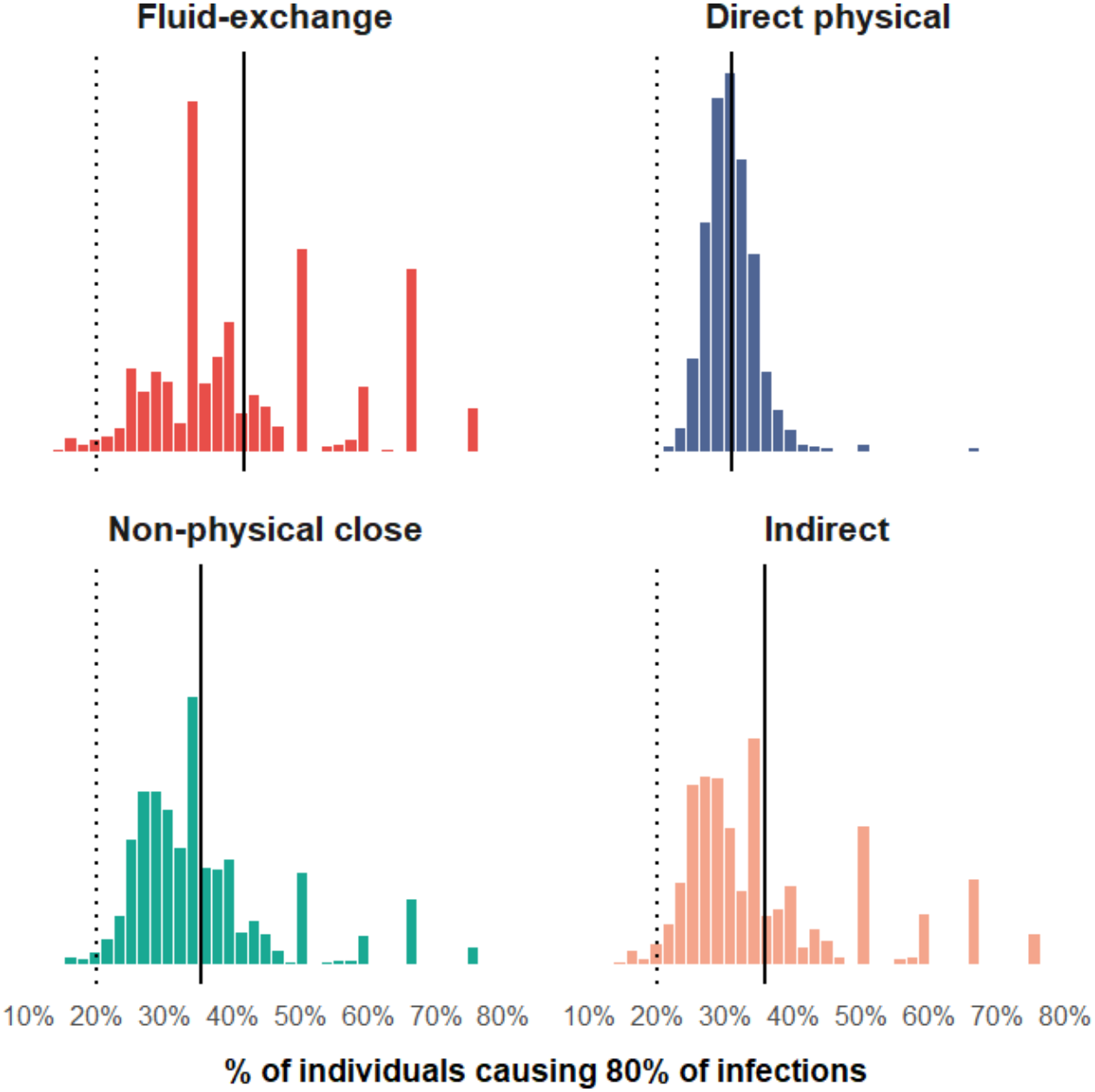
Variation in transmission skew across social behaviour types. Histograms show the proportion of individuals required to account for 80% of secondary infections across outbreaks simulated on empirical social networks. Colours indicate social behaviour types: fluid-exchange (red), direct physical (blue), non-physical close (green), and indirect association (orange). Solid vertical lines indicate the mean proportion of individuals required to generate 80% of transmission within each behaviour type, while the dotted vertical line marks the 20% threshold of the 20–80 Pareto rule.

Although Pareto-like patterns of transmission heterogeneity have been reported in natural disease systems, our simulations do not reproduce the 20–80 benchmark (45). This divergence indicates that variation in social behaviour, and specifically contact heterogeneity alone, is likely insufficient to generate extreme skew in infectious disease transmission. High levels of superspreading in natural systems therefore likely require additional sources of variation in individual infectiousness, such as parasite/pathogen shedding (5), although some empirical estimates of extreme superspreading may themselves be inflated by noisy sampling and data collection biases (46). Because our simulations isolate variation in social structure while allowing stochastic variation in infectious periods, the absence of Pareto-like skew suggests that network structure alone is unlikely to generate extreme transmission heterogeneity across the networks in our sample. This suggests that pronounced superspreading in natural systems may instead arise through interactions between network structure and additional sources of biological heterogeneity in infectiousness (47). Superspreading therefore may be particularly likely when high-contact individuals also exhibit elevated infectiousness or shedding intensity, creating covariance between transmission opportunity and transmission potential (46, 48), although disease-induced sickness behaviours may change covariance by altering contact rates in sick individuals (49, 50). This distinction is important: network heterogeneity constrains the opportunity for transmission, but immunological or physiological mediated differences in shedding intensity determine how strongly those opportunities translate into realised secondary infections. In addition, temporally dynamic contact structures and complex or higher-order transmission processes may also contribute to transmission heterogeneity by making successful transmission dependent on repeated exposures or specific interaction contexts (42, 51, 52). Consequently, interventions that target a small fraction of individuals (often proposed under superspreading frameworks) may be less effective at reducing transmission when these additional sources of heterogeneity are absent. For example, network position has been used to identify white-tailed deer as potential targets for removal (29), yet our results suggest that contact structure alone may be insufficient to predict who drives transmission.

### What contributes to the emergence of superspreading

We use a multivariate mixed-effects model (Table 1; Figure 2) to model transmission heterogeneity and outbreak size as a function of network density, modularity, degree heterogeneity, and network size. Transmission heterogeneity was quantified as the proportion of the network responsible for 80% of transmission, such that lower or negative values indicate greater superspreading. Social network structure had statistically clear but modest effects on both epidemic outcomes, suggesting that additional processes may also contribute to variation in transmission dynamics. We find that increasing density (*β* = *−*0.07, 95% CI [*−*0.10, *−*0.04]) and degree heterogeneity (*β* = *−*0.137, 95% CI [*−*0.16, *−*0.10]) is associated with increased transmission heterogeneity, while increasing network modularity is associated with reduced transmission heterogeneity (*β* = 0.078, 95% CI [0.06, 0.1]). The relatively strong effect of degree heterogeneity aligns with theoretical expectations, as variation in contact number creates individuals with substantially more transmission opportunities than others, increasing the potential for superspreading. Less superspreading with modularity suggests that greater community structure may limit transmission heterogeneity by constraining transmission between otherwise densely connected groups. The density effect was initially surprising, as our model suggested that superspreading increased with network density. Since *R*_0_ depends on transmission parameters (*τ* and *γ*), and network structure, increasing density increases the average number of contacts and therefore the expected number of onward secondary infections. This can increase *R*_0_, facilitating higher attack rates (outbreak proportion), which may influence the observed distribution of secondary infections. Nevertheless, density is not the only network feature that can contribute to transmission heterogeneity. Sexual contact networks can exhibit superspreading dynamics despite low density, particularly where high degree heterogeneity coincides with high transmission potential *R*_0_, allowing substantial attack rates even in relatively sparse networks (53). Our results are consistent with findings by (54), who showed that both mean degree and degree variance were positively associated with *R*_0_ and infection prevalence, suggesting that networks with greater connectivity and degree heterogeneity may support more extensive transmission. However, their study was purely theoretical, highlighting the need to investigate these relationships further using empirical networks.

**Table 1.** Posterior estimates from the multivariate model of the proportion of individuals causing 80% of transmission and outbreak proportion. Values are posterior means with 95% credible intervals (CI).

| Response / structure | Predictor / component | Posterior mean | Lower 95% CI | Upper 95% CI |
|---|---|---|---|---|
| *Fixed effects* |  |  |  |  |
| Proportion causing 80% of transmission | Intercept | 0.41882 | 0.31084 | 0.52568 |
| Outbreak proportion | Intercept | -1.18664 | -1.23668 | -1.13712 |
| Proportion causing 80% of transmission | Density | -0.07028 | -0.09718 | -0.04314 |
| Outbreak proportion | Density | 0.03640 | 0.02167 | 0.05241 |
| Proportion causing 80% of transmission | Modularity | 0.07793 | 0.06086 | 0.09611 |
| Outbreak proportion | Modularity | -0.05193 | -0.06202 | -0.04212 |
| Proportion causing 80% of transmission | Degree CV | -0.13724 | -0.16335 | -0.10812 |
| Outbreak proportion | Degree CV | -0.09748 | -0.11260 | -0.08052 |
| Proportion causing 80% of transmission | Network size | -0.34730 | -0.36974 | -0.32329 |
| Outbreak proportion | Network size | 0.21354 | 0.20154 | 0.22725 |
| Proportion causing 80% of transmission | Transmission category: Medium | -0.17214 | -0.18121 | -0.16292 |
| Outbreak proportion | Transmission category: Medium | 0.82799 | 0.82373 | 0.83188 |
| Proportion causing 80% of transmission | Transmission category: High | -0.26857 | -0.28514 | -0.25046 |
| Outbreak proportion | Transmission category: High | 1.15426 | 1.14638 | 1.16191 |
| *Species-level variance* |  |  |  |  |
| Proportion causing 80% of transmission | Variance | 0.11699 | 0.06971 | 0.17052 |
| Outbreak proportion | Variance | 0.02041 | 0.01124 | 0.03025 |
| *Network-level variance* |  |  |  |  |
| Proportion causing 80% of transmission | Variance | 0.011405 | 0.009272 | 0.013492 |
| Outbreak proportion | Variance | 0.004289 | 0.003614 | 0.004983 |
| *Residual variance–covariance* |  |  |  |  |
| Proportion causing 80% of transmission | Variance | 1.24016 | 1.23478 | 1.24570 |
| Both responses | Covariance | -0.03424 | -0.03593 | -0.03240 |
| Outbreak proportion | Variance | 0.24969 | 0.24856 | 0.25080 |

*Note:* Continuous predictors were standardised. Low transmission was the reference category. Model DIC = 1,763,727; posterior sample size = 5,500.

**Fig. 2.**
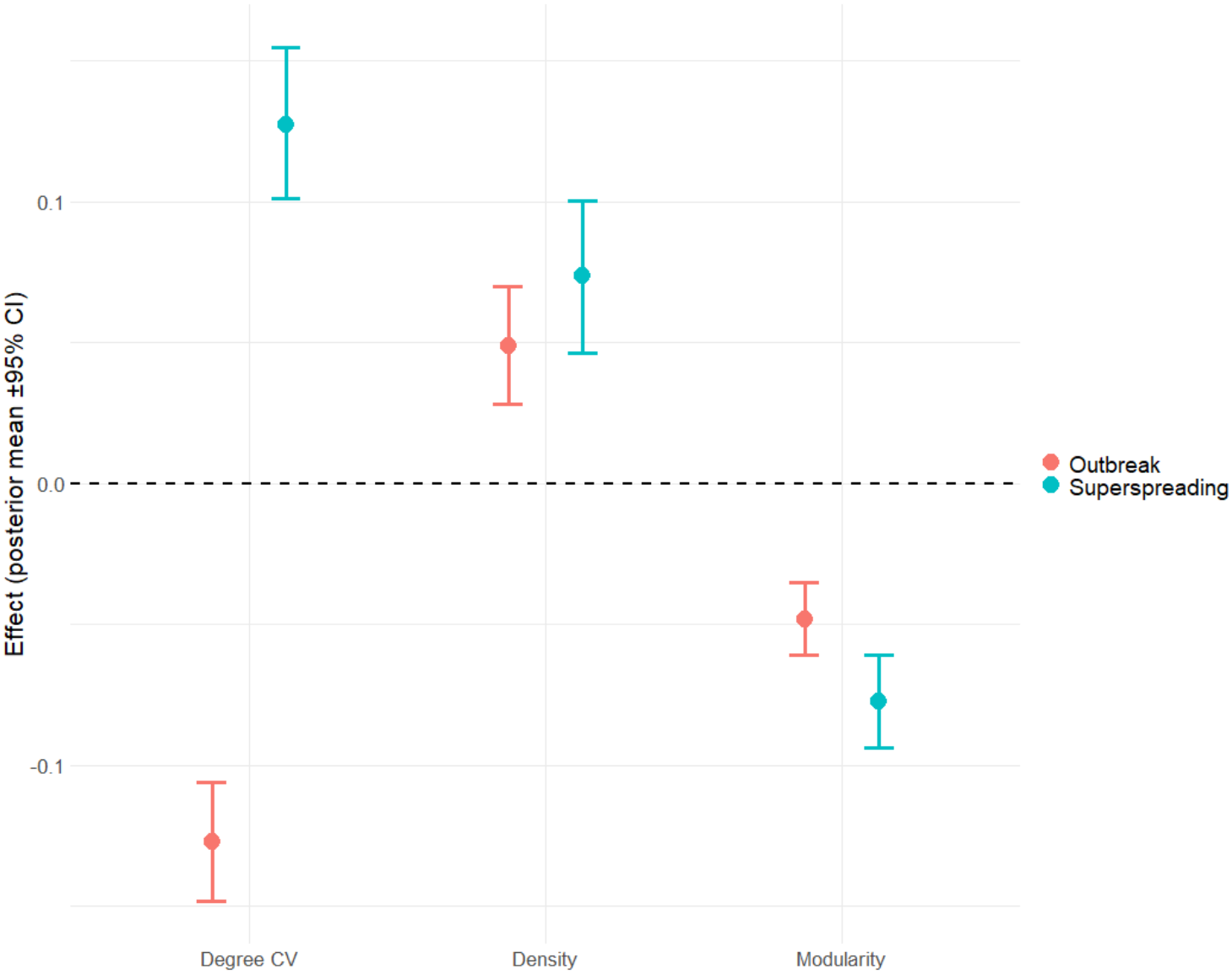
Effects of network structure on epidemic size and transmission heterogeneity. Points show posterior means and bars show 95% credible intervals from our multivariate model. Model responses are outbreak proportion (red) and superspreading (teal). The superspreading measure (proportion of individuals required for 80% of transmission) axis is flipped, such that higher values indicate greater superspreading. Predictors (Density, Modularity, Degree CV) are standardised. The dashed line indicates no effect.

We explored this relationship further using an additional model incorporating a nonlinear effect of density (Supplementary Information). Our analysis indicated that the positive relationship between density and superspreading was strongest at lower-to-intermediate densities before levelling off at higher densities (Supplementary Figure 1). The positive relationship between density and superspreading may partly reflect the effect of increasing density on attack rate. As more individuals become infected, there are greater opportunities for individual differences to contribute to variation in the number of secondary infections. However, this effect was strongest at lower densities, where stochastic variation in transmission outcomes may have a greater influence on the resulting distribution of secondary infections. However, we see no networks in the ASNR dataset occupy the high density, high degree-CV region of parameter space (Figure 4). This reflects a structural constraint, as in highly dense networks, most individuals are connected to many others, limiting the possible variance in the number of connections between individuals and therefore the potential for high degree CV. Consequently, the negative correlation between density and degree CV (*r* = *−*0.7) may partly reflect the network structures represented in our dataset. However, increasing the taxonomic and structural diversity of networks in animal social network repositories could help establish the extent to which these structural constraints limit the combinations of density and degree heterogeneity observed in nature, and how closely networks can approach their theoretical limits.

Network density is positively associated with outbreak size (*β* = 0.036, 95% CI [0.02, 0.05]), consistent with increased contact opportunities facilitating more transmission (10, 55). In contrast, modularity is negatively associated with outbreak size (*β* = *−*0.05, 95% CI [*−*0.06, *−*0.0.04]), reflecting the role of community structure in constraining spread within subgroups and limiting transmission across the wider network (25, 56, 57). Degree heterogeneity is also negatively associated with outbreak size (*β* = *−*0.097, 95% CI [*−*0.11, *−*0.08]), highlighting that uneven contact distributions concentrate transmission among a subset of individuals, thereby having the potential to limit wider dissemination across the network. Although degree heterogeneity increased transmission heterogeneity, outbreaks were smaller overall. This pattern is consistent with theoretical predictions that highly skewed transmission can limit epidemic growth by increasing the probability of stochastic fadeout, despite similar average transmission potential (*R*_0_) (26, 27). Overall, the highest levels of transmission heterogeneity were observed in denser networks with high degree heterogeneity and low modularity, indicating that superspreading patterns arise from the combined effects of multiple aspects of network structure rather than degree variation alone (58).

The variance components (Table 1) show that residual variance for transmission heterogeneity (1.24, 95% CI [1.23, 1.25]) was substantially larger than that for epidemic outbreak size (0.25, 95% CI [0.25, 0.25]), while variance attributable to species (0.12, 95% CI [0.07, 0.17] for heterogeneity; 0.02, 95% CI [0.01, 0.03] for outbreak size) and network-within-species (0.011, 95% CI [0.009, 0.013] for heterogeneity; 0.004, 95% CI [0.004, 0.005] for outbreak size) remained comparatively small. This indicates that the extent of superspreading was highly variable even within the same network structure, suggesting that stochastic transmission dynamics play a major role in determining which individuals generate disproportionate spread in our sample of real world networks (43). Additionally, larger networks were associated with both larger outbreaks (0.21, 95% CI [0.20, 0.23]) and greater transmission heterogeneity (*−*0.35, 95% CI [*−*0.37, *−*0.32]), showing that the size of a network may be relevant to understanding both outbreak extent and the distribution of transmission across individuals. Consequently, although social network structure influenced transmission heterogeneity, network properties alone may have limited power to predict extreme superspreading events or identify superspreaders for targeted control. Thus, the extent of superspreading in natural populations likely depends not only on contact structure, but on how network organisation, pathogen traits, and stochastic transmission processes interact to shape actual transmission outcomes.

### Social behaviour type and network structure

We show that different social behaviour types generate distinct network structures (Figure 3; full model results in Supplementary Information). Given our earlier finding that transmission heterogeneity is associated with high degree heterogeneity, low modularity, and high density, we evaluated which social behaviour types tend to produce these network characteristics. We build on Collier et al. (2022) by nearly doubling the number of empirical networks analysed (232 to 421), recovering broadly consistent patterns across behaviour types (37, 38). Specifically, networks arising from fluid-exchange behaviours as well as indirect association networks, exhibit greater heterogeneity in degree distributions, reflecting larger variation in the number of contacts among individuals. These networks also tend to be less dense overall. In contrast, networks formed by direct physical and non-physical close interactions, are generally denser and exhibit more homogeneous degree distributions, indicating more evenly distributed social contacts across individuals. This may explain why fluid-exchange and indirect association networks display broad variability in transmission heterogeneity, yet do not consistently exhibit extreme superspreading. Although degree heterogeneity can promote uneven transmission, lower network density may constrain overall transmission and attack rates (54). This highlights the importance of considering degree heterogeneity alongside network density when understanding the emergence of superspreading.

**Fig. 3.**
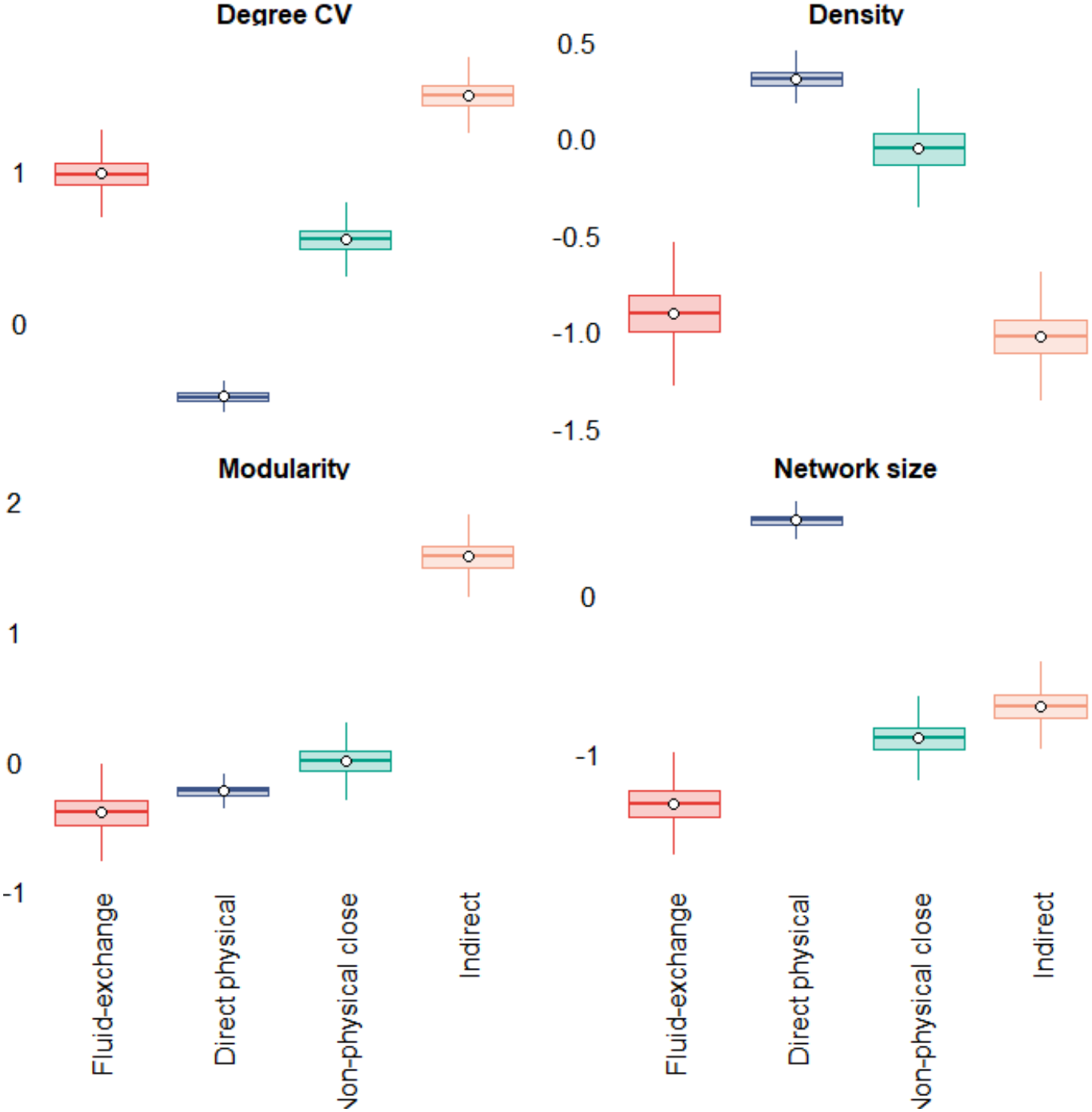
Effects of social behaviour type on social network structure. Boxplots show posterior distributions from the multivariate model of degree heterogeneity (degree CV), density, modularity, and network size across social behaviour types (Fluid-exchange, Direct physical, Non-physical close and Indirect contact)

**Fig. 4.**
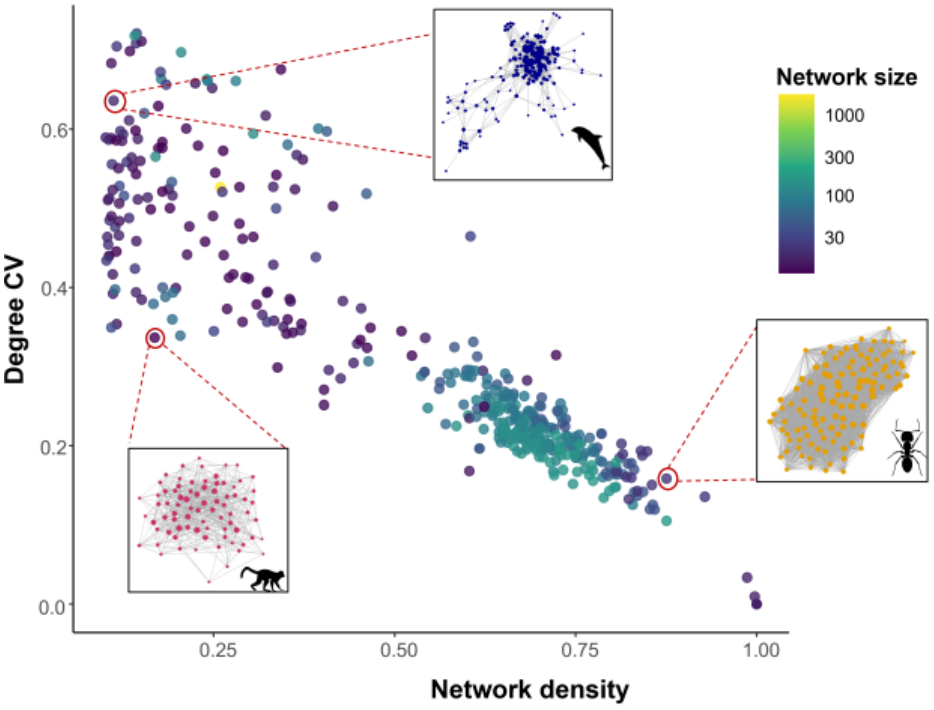
Relationship between network density and the coefficient of variation (CV) of degree. Points are coloured by network size. Three example networks from the Animal Social Network Repository, illustrating different combinations of density and degree CV, are highlighted.

These differences in network structure across social behaviour types are expected given the behavioural constraints and costs associated with different forms of social interaction. Fluid-exchange behaviours such as mating or trophallaxis are typically infrequent, selective, and often constrained by physiology, social hierarchy, or reproductive strategy, which naturally limits network density while promoting overdispersion in contact numbers as a small subset of individuals engage disproportionately in these interactions (59, 60). In contrast, close-contact behaviours can often arise through repeated interactions among many group members, producing broadly connected social networks that reflect routine social exposure (61). Indirect association networks reflect shared space use and temporal overlap rather than direct interaction, and can exhibit clear community structuring arising from movement patterns and demographic assortment (62). Such processes may generate variation in individual connectivity depending on space use, territoriality, and resource distribution. Together, these behavioural constraints provide a mechanistic explanation for why contact network structure systematically varies with social behaviour type, and why some behaviours are more likely than others to generate the structural conditions associated with heterogeneous disease spread.

The behavioural categories defined in (38) are based on pathogen transmission mode, providing a useful framework for grouping behaviours by epidemiological relevance. Although the original work groups behaviours such as dominance and grooming together despite potentially different structural effects, the relatively narrow distribution of transmission heterogeneity within the direct physical category in our results (Figure 1) suggests these behaviours are structurally similar in this context. Notably, the networks in our dataset span only moderate levels of degree heterogeneity (degree CV: 0–0.89; mean = 0.31), consistent with empirical animal social systems but lacking the extreme heavy-tailed structure often assumed in theoretical epidemiological models (4, 63). Consequently, the broad range of animal social networks examined here suggests that naturally occurring contact structures are generally less structurally heterogeneous than the highly skewed theoretical networks often used in transmission models, and are therefore less likely to generate extreme transmission heterogeneity through network structure alone. A particular limitation of our dataset is that the transmission relevance of observed social associations is largely unknown. Because pathogen transmission may depend on factors such as the timing, duration, or spatial proximity of interactions, the distribution of transmission-relevant contacts may differ from that represented in the available network data.

Another challenge is that many species are represented in only a limited number of behavioural categories, making it difficult to fully disentangle behaviour-type effects from species-specific social structure, although we account for this in the model through random effects. A more comprehensive analysis would require data from the same species across multiple behavioural types, enabling direct within-species comparisons of network structure. MacaqueNet provides a useful example, as it contains multiple network types from the same populations, although it is limited to macaques (64). Expanded data sharing and growing cross-species resources such as the ASNR, which can incorporate additional behavioural types, will therefore be essential for improving comparative inference on how social behaviour shapes network structure and, ultimately, disease transmission dynamics. Additionally, our analyses use unweighted networks, meaning they do not capture variation in interaction frequency or strength. Future research incorporating weighted networks could therefore provide a more nuanced understanding of how variation in contact intensity, alongside network structure, shapes transmission dynamics.

### Pathogen traits and superspreading

As expected, the mixed-effects model (Table 1) shows a clear increase in epidemic outbreak size with increasing *τ* –*γ* category, representing combinations of higher transmission rates (*S → I*) and lower recovery rates (*I → R*) (2). Transmission heterogeneity also increased with higher *τ* –*γ* (Supplementary Figure 2). Relative to the Low category, the Medium category reduced the fraction of individuals required to generate 80% of cases by approximately 0.17 units, while the High category reduced it by approximately 0.27 units (95% CI excluding zero in both cases), indicating that transmission became increasingly concentrated among fewer individuals as transmissibility increased. This indicates progressively stronger superspreading within a given social network, under higher transmission conditions, where attack rates are higher. However, this effect is unlikely to operate independently of network structure. The density threshold required for sustained spread is likely lower under high-transmission conditions, meaning that increases in *τ* –*γ* may have especially strong effects in sparse but heterogeneous networks, where higher transmissibility allows infections to persist long enough to reach highly connected individuals and generate more skewed transmission outcomes.In addition, reduced stochastic truncation of transmission chains at higher *τ* –*γ* could make infections more likely to reach highly connected individuals, potentially producing more skewed offspring distributions. This indicates a relative increase in transmission skew with transmissibility *within a given network*, rather than evidence that high transmissibility is required to generate superspreading. For example, MERS-CoV has exhibited substantial transmission heterogeneity despite a relatively low estimated *R*_0_ (65).

Additionally, although a simple Pearson’s correlation between superspreading and outbreak size was negative (*r* = *−*0.5), the residual covariance estimated from the multivariate model was close to zero (posterior covariance = *−*0.03), indicating little remaining association after accounting for shared effects of network structure and other model predictors. This suggests that, once differences in network structure, including density which is likely driving attack rate, are accounted for, outbreaks with more superspreading are not necessarily larger outbreaks. Instead, both outcomes appear to respond independently to underlying features of the network and pathogen transmission process. This is consistent with previous work showing that superspreading does not scale directly with epidemic size, but instead depends on multiple transmission and infection-duration traits that jointly shape outbreak dynamics (41, 47, 66).

### Conclusions

Overall, our results indicate that transmission heterogeneity in animal social networks is typically moderate rather than extreme, with transmission dynamics generally remaining sub-Pareto and only rarely conforming to the classic 20-80 pattern. Instead, transmission heterogeneity appears to emerge from the combined effects of network structure, and stochastic transmission processes, with pathogen traits modulating the extent to which these differences are seen. Although degree heterogeneity was a strong predictor of the extent of superspreading, our results suggest that high network density, mediated through facilitating higher attack rates, may provide an alternative structural context in which superspreading can emerge despite more moderate degree heterogeneity. Our results demonstrate that variation in transmission is unlikely to be solely determined by social behaviour variation, but by other factors of individual heterogeneity, such as pathogen shedding, interact with underlying social organisation to shape outbreak dynamics. Consequently, predicting and managing superspreading in natural populations will likely require integrating social network structure with biological sources of heterogeneity.

## 1. Methods

### Network data

Empirical social networks were obtained from the Animal Social Network Repository (ASNR) v3.0 (34, 37). We retained networks with *≥* 20 individuals and density *≥* 0.1, yielding 421 networks across 47 species. For each network, we extracted the largest connected component to ensure infection could potentially reach all individuals. Network measures- degree heterogeneity, edge density, network size, and modularity (67) were calculated in NetworkX (68). Degree heterogeneity was defined as the coefficient of variation of degree (standard deviation divided by the mean). Network metrics were combined with ASNR metadata to obtain the species and social behaviour type information of each network. Following Collier et al., we classified networks into four behavioural categories based on intimacy and pathogen transmission modes: fluid-exchange, direct physical, non-physical close, and indirect contact (38). Fluid-exchange interactions involved transfer of bodily fluids (e.g., mating, trophallaxis). Direct physical contacts included grooming, aggression, and other physical touch. Non-physical close contacts represented close spatial proximity where droplet transmission could occur, and indirect contacts captured temporal co-occurrence like asynchronous resource-sharing interactions.

### Epidemic models

Infectious disease outbreaks were simulated using the Epidemics on Networks (EoN) Python package (69). We implemented an SIR model with a Gillespie event-driven algorithm, which directly samples the timing and type of infection and recovery events to generate an exact transmission history (70). For each network, we ran 1,000 simulations, seeding infection in a single randomly chosen individual per run.

Transmission rates varied across *τ* ∈ *{*0.00025, 0.001, 0.0025, 0.005, 0.01*}* and recovery rates across *γ* ∈ *{*0.01, 0.02, 0.05*}*, spanning a broad range of pathogen transmissibility and recovery rates. Each outbreak proceeded until no further infections could occur (epidemic burnout or complete infection of susceptibles). Recovery events occurred at rate *γ*, resulting in exponentially distributed infectious periods with a mean duration of 1*/γ*. Birth and death processes were not included. Analyses were restricted to “large” outbreaks, defined as final size *≥* 10% of nodes infected.

### Superspreading metric

Transmission heterogeneity was quantified using a Pareto-based metric: individuals were ranked by the number of secondary infections they generated, and we calculated the minimal fraction of infected individuals required to account for 80% of transmission.

### Statistical models

We fitted Bayesian multivariate mixed-effects models in MCMCglmm to examine how network structure and pathogen traits influence transmission heterogeneity and epidemic outbreak size. Fixed effects included network measures (density, modularity, degree heterogeneity) and epidemiological parameters (transmission-to-recovery rate ratio (*τ /γ*)), Network size (number of nodes) was included as a control to account for structural scaling effects, as network metrics often covary with system size. To improve model stability and comparability of effect sizes, bounded proportion variables (network density, transmission heterogeneity, and outbreak proportion) were logit-transformed after boundary clipping, positively skewed predictors (degree heterogeneity and network size) were log-transformed, modularity was retained on its original scale, and all continuous predictors and response variables were subsequently z-standardised (mean = 0, SD = 1). The transmission-recovery ratio (*τ /γ*) was grouped into low, medium, and high categories based on terciles to allow comparison. We allowed the response variables superspreading and epidemic outbreak size to covary at the residual level to test whether they were associated beyond the effects of model predictors. To test whether social behaviour type influences network structure, we fitted a second multivariate model with network measures as joint responses and social behaviour category as the predictor. Both models included random intercepts for networks nested within species to account for hierarchical structure, and were fitted using weakly informative inverse-Wishart priors for the random-effect and residual covariance matrices, with diffuse priors for fixed effects. Models were run for 65,000 iterations with a burn-in of 10,000 and thinning interval of 10.

