## Supplementary Information for "How extreme is infectious disease superspreading in animal social networks?"

Supplementary Information Contents

- Full model results from main text model 2 (how social behaviour type predicts network structure)
- Plot showing the relationship of tau/gamma (pathogen transmissibility and recovery rates) with transmission heterogeneity
- Additional model showing the non linear effect of density on transmission heterogeneity

Main model full results

| **Response/ Structure** | **Predictor/Component** | **Posterior Mean** | **Lower 95% CI** | **Upper 95% CI** | **pMCMC** |
| --- | --- | --- | --- | --- | --- |
| Density | Contact: Direct physical | 0.3113 | 0.2064 | 0.4108 | <0.0001 |
| Modularity | Contact: Direct physical | −0.2287 | −0.3266 | −0.1317 | <0.0001 |
| Degree CV | Contact: Direct physical | −0.4973 | −0.5725 | −0.4170 | <0.0001 |
| Network size | Contact: Direct physical | 0.4694 | 0.3841 | 0.5520 | <0.0001 |
| Density | Contact: Non-physical close | −0.0549 | −0.2801 | 0.1798 | 0.635 |
| Modularity | Contact: Non-physical close | −0.0024 | −0.2251 | 0.2163 | 0.977 |
| Degree CV | Contact: Non-physical close | 0.5437 | 0.3597 | 0.7190 | <0.0001 |
| Network size | Contact: Non-physical close | −0.9043 | −1.1020 | −0.7078 | <0.0001 |
| Density | Contact: Indirect | −1.0258 | −1.2643 | −0.7729 | <0.0001 |
| Modularity | Contact: Indirect | 1.5736 | 1.3458 | 1.8077 | <0.0001 |
| Degree CV | Contact: Indirect | 1.5043 | 1.3223 | 1.6896 | <0.0001 |
| Network size | Contact: Indirect | −0.7021 | −0.9024 | −0.4920 | <0.0001 |
| Density | Contact: Fluid-exchange | −0.9055 | −1.1843 | −0.6441 | <0.0001 |
| Modularity | Contact: Fluid-exchange | −0.3959 | −0.6688 | −0.1142 | 0.007 |
| Degree CV | Contact: Fluid-exchange | 0.9814 | 0.7705 | 1.2014 | <0.0001 |
| Network size | Contact: Fluid-exchange | −1.3183 | −1.5488 | −1.0786 | <0.0001 |
| **Network-level variance** |  |  |  |  |  |
| Density | Variance | 0.3673 | 0.0457 | 0.7198 |  |
| Modularity | Variance | 0.3510 | 0.0328 | 0.6278 |  |
| Degree CV | Variance | 0.2153 | 0.0366 | 0.4053 |  |
| Network size | Variance | 0.2728 | 0.0422 | 0.4939 |  |
| **Residual variance** |  |  |  |  |  |
| Density | Variance | 0.3746 | 0.0295 | 0.7016 |  |
| Modularity | Variance | 0.3094 | 0.0346 | 0.6179 |  |
| Degree CV | Variance | 0.2336 | 0.0490 | 0.4197 |  |
| Network size | Variance | 0.2652 | 0.0367 | 0.4903 |  |

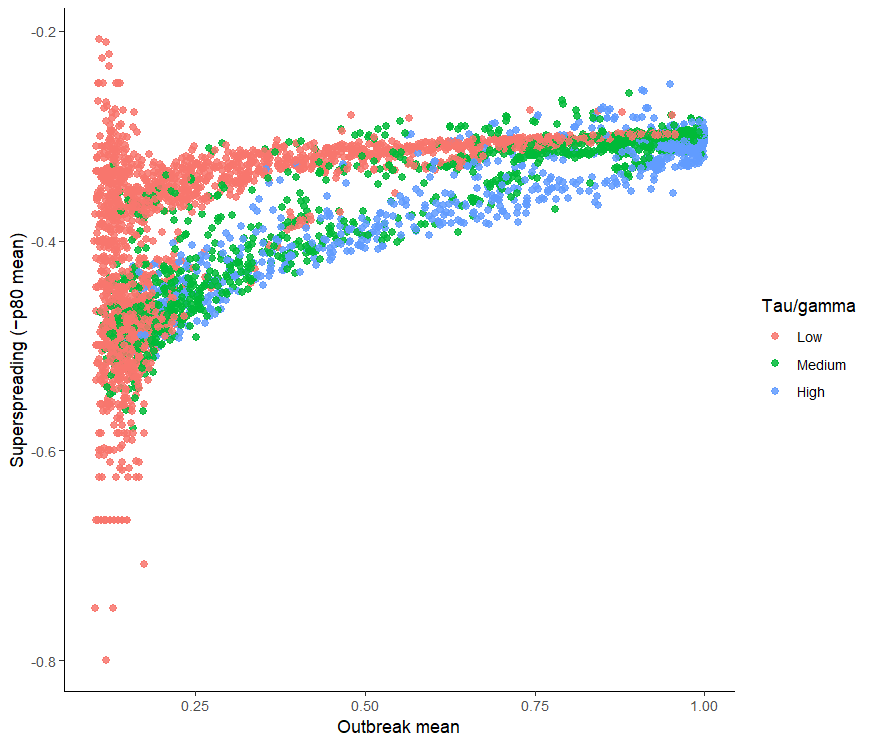
Transmissibility and recovery

**Supplementary Figure 1**: Relationship between mean outbreak size (proportion infected) and superspreading across simulations. Points are coloured by *τ*–*γ* category (orange = Low, green = Medium, blue = High). The superspreading measure (proportion of individuals required for 80% of transmission) axis is flipped, such that higher values indicate greater superspreading.

Additional model: non linear effects of density

To test whether the effect of edge density on transmission heterogeneity was nonlinear, we refitted the multivariate mixed-effects model described in the main text with density modelled as a natural cubic spline. As in the main model, transmission heterogeneity (proportion of network responsible for 80% transmission) and outbreak proportion were modelled as responses in MCMCglmm, with all variables z-standardised. Density was logit-transformed and z-standardised, then expanded into a three-degree-of-freedom natural spline basis (splines::ns). All other fixed effects were unchanged. Random effects, residual structure, priors, and MCMC settings followed the main model. The chain was run for 65,000 iterations with a burn-in of 10,000 and thinning interval of 10, yielding 5,500 posterior samples, with effective sample sizes ≥ 5,500 for all parameters.

| **Response / Structure** | **Predictor / Component** | **Posterior Mean** | **Lower 95% CI** | **Upper 95% CI** | **pMCMC** |
| --- | --- | --- | --- | --- | --- |
| **Fixed effects** |  |  |  |  |  |
| Proportion causing 80% of transmission | Intercept | 1.1048 | 0.9480 | 1.2578 | <0.0001 |
| Outbreak proportion | Intercept | −1.8238 | −1.8770 | −1.7692 | <0.0001 |
| Proportion causing 80% of transmission | Density (spline 1) | −1.4077 | −1.7268 | −1.0958 | <0.0001 |
| Outbreak proportion | Density (spline 1) | 0.8633 | 0.7463 | 0.9741 | <0.0001 |
| Proportion causing 80% of transmission | Density (spline 2) | −2.0765 | −2.4383 | −1.7004 | <0.0001 |
| Outbreak proportion | Density (spline 2) | 1.7329 | 1.5920 | 1.8592 | <0.0001 |
| Proportion causing 80% of transmission | Density (spline 3) | −0.8924 | −1.1453 | −0.6475 | <0.0001 |
| Outbreak proportion | Density (spline 3) | 0.5519 | 0.4642 | 0.6397 | <0.0001 |
| Proportion causing 80% of transmission | Modularity | 0.0266 | 0.0082 | 0.0462 | 0.005 |
| Outbreak proportion | Modularity | −0.0029 | −0.0103 | 0.0041 | 0.432 |
| Proportion causing 80% of transmission | Degree CV | −0.2238 | −0.2587 | −0.1905 | <0.0001 |
| Outbreak proportion | Degree CV | −0.0357 | −0.0479 | −0.0230 | <0.0001 |
| Proportion causing 80% of transmission | Network size | −0.3456 | −0.3678 | −0.3249 | <0.0001 |
| Outbreak proportion | Network size | 0.2056 | 0.1980 | 0.2133 | <0.0001 |
| Proportion causing 80% of transmission | Transmission category: Medium | −0.1730 | −0.1819 | −0.1637 | <0.0001 |
| Outbreak proportion | Transmission category: Medium | 0.8277 | 0.8238 | 0.8319 | <0.0001 |
| Proportion causing 80% of transmission | Transmission category: High | −0.2701 | −0.2877 | −0.2530 | <0.0001 |
| Outbreak proportion | Transmission category: High | 1.1550 | 1.1467 | 1.1623 | <0.0001 |
| **Species-level variance** |  |  |  |  |  |
| Proportion causing 80% of transmission | Variance | 0.0805 | 0.0471 | 0.1211 |  |
| Outbreak proportion | Variance | 0.0061 | 0.0032 | 0.0094 |  |
| **Network-level variance** |  |  |  |  |  |
| Proportion causing 80% of transmission | Variance | 0.0095 | 0.0079 | 0.0114 |  |
| Outbreak proportion | Variance | 0.0012 | 0.0010 | 0.0015 |  |
| **Residual variance–covariance** |  |  |  |  |  |
| Proportion causing 80% of transmission | Variance | 1.2402 | 1.2347 | 1.2456 |  |
| Both responses | Covariance | −0.0342 | −0.0359 | −0.0324 |  |
| Outbreak proportion | Variance | 0.2497 | 0.2486 | 0.2508 |  |

**Network density**

**Transmission heterogeneity (lower = more)**

**Supplementary Figure 2:** Model-predicted relationship between network density (z- standardised) and the proportion of individuals responsible for 80% of transmission (z- standardised). The solid line represents posterior mean predictions, and the shaded region represents the 95% confidence interval. Lower predicted values indicate greater concentration of transmission among fewer individuals.
